# When to attack and how: the evolution of quorum sensing thresholds and virulence factor production in obligate killer pathogens

**DOI:** 10.64898/2026.12.16.774644

**Authors:** Rokeya Rahman, Ann Tate, Jeremy Van Cleve

## Abstract

The evolution of virulence in obligate killer pathogens involves a trade-off: parasites must balance exploiting host resources with the risk of killing the host too quickly, which would limit transmission opportunities. To explore how pathogens navigate this trade-off, we developed a mathematical model of within-host dynamics for insect septic infections caused by quorum-sensing entomopathogenic bacteria such as *Bacillus thuringiensis*, *Serratia marcescens*, or *Xenorhabdus spp*. The model tracks bacterial replication, virulence factor production, host immune responses, and host damage. We focus on four key parameters that shape how quorum-sensing and immune responses interact to influence infection outcomes. Specifically, we examine how virulence factor cost and immune efficiency affect the role of quorum-sensing threshold density in determining microbial density at host death (a proxy for transmission). We also investigate how the relative investment in destructive versus immunosuppressive virulence factors alters infection outcomes across different immune and cost conditions. Our results show that efficient host immunity favors greater investment in immunosuppressive factors, especially when the cost of virulence is low. In contrast, when virulence production is costly and immunity is strong, pathogen fitness exhibits a sharp optimum with respect to the quorum-sensing threshold. If bacteria activate too early or too late, their fitness drops sharply - a pattern we refer to as a “cliff-edge” optimum. These findings illustrate how the immune environment and physiological trade-offs shape the evolution of virulence timing and allocation strategies and provide insight into when pathogens may prioritize immune suppression over direct host damage.

## Introduction

Parasites are among the most abundant life forms on Earth (Poulin and Morand, 2000), and understanding their evolution is essential to predict their impacts on human, agricultural, wild plant, and animal populations (De Roode et al., 2008). Because parasites depend on their hosts for survival and transmission, selection often favors traits that will increase within-host growth or transmission, even when these traits harm the host. One of the key mechanisms that causes this harm is the production of virulence factors, which include toxins, enzymes, or cell-surface structures that help microbes colonize, evade the immune system, acquire nutrients, respond to environmental changes, and ultimately persist and spread (Casadevall and Pirofski, 2009). While increased virulence may enhance parasite fitness in the short term, excessively high levels can be detrimental if they lead to rapid host death before transmission occurs. This creates a trade-off: parasites must replicate within their hosts to transmit to new hosts, but in doing so, they deplete host resources and often damage host tissues. This tradeoff between virulence and transmission was first emphasized by Anderson and May (1982) and has since been applied more broadly to the theory of virulence evolution (Lenski and May, 1994; Jensen et al., 2006). According to this theory, excessive harm may kill the host before transmission occurs or even lead to the extinction of the host population, while overly benign infections reduce transmission rates, putting less virulent strains at a competitive disadvantage (Turner et al., 2021). Therefore, parasite fitness is maximized at an intermediate level of virulence that balances sufficient replication with preservation of transmission opportunities to new hosts (Anderson and May, 1982; Lenski and May, 1994).

However, virulence is not always expected to evolve to an intermediate value. The optimal level of virulence depends on the ecological context and transmission mode, and selection can shift substantially away from this intermediate optimum (Alizon et al., 2009; Jones et al., 2010; Gibson et al., 2015). For example, vertically transmitted parasites, which pass from parent to offspring, are expected to evolve low virulence because their transmission depends on host survival, so they must ensure the host survives long enough for reproduction (Ebert, 2013; Parker et al., 2021). In contrast, horizontally transmitted microbes can afford to be more harmful, and some can spread only by killing their host (Bérénos et al., 2009). For these obligate-killer pathogens, which require host death for transmission, the classical virulence-transmission trade-off is fundamentally altered: killing the host is not a cost of reproduction but a prerequisite for transmission. This decoupling creates a novel evolutionary problem. Rather than balancing virulence against transmission, obligate killers face a trade-off in timing: killing the host too early can reduce within-host growth and propagule or spore production, whereas killing too late risks clearance by the immune system (Raymond et al., 2009). The question then becomes not “how much harm?” but “when to kill?”, which is significantly influenced by the dynamics of host immunity.

In a simple obligate killer model, early host killing is favored because it maximizes microbial fitness by faster release of the progeny and transmission to new hosts (MacDonald et al., 2022). Previous theoretical models of obligate killer pathogens predict that, in the absence of biological constraints, parasites should evolve ever-increasing virulence (Lenski and May, 1994; Ebert and Weisser, 1997; Sasaki and Godfray, 1999; Caraco and Wang, 2008). However, the virulence factors that contribute to killing are metabolically costly to produce; expressing these factors can create resource costs that inhibit growth or replication, leading to trade-offs in how pathogens allocate limited resources (Peyraud et al., 2016). For example, high densities of *Bacillus thuringiensis* are associated with reduced virulence (slower host killing), which can allow more within-host growth and increase spore production, reflecting a trade-off between virulence and pathogen reproduction (Raymond et al., 2009). In addition, virulence factors can act as public goods shared among cells. As virulence factor production carries a cost by diverting resources away from growth and replication, non-producing mutants avoid this cost, grow faster within hosts, displace producers, and thereby reduce overall virulence. Thus, selection for infectivity across host populations can increase virulence by favoring strains that successfully colonize new hosts and preventing cheating that reduces virulence (Dimitriu et al., 2023). These dynamics suggest that optimal virulence in obligate killers may depend on ecological and evolutionary constraints rather than increasing indefinitely.

Virulence factors are functionally diverse and do not fall neatly into a single category. Some promote tissue invasion or nutrient acquisition, while others suppress host immune responses or facilitate transmission. Because these functions can differ in cost and benefit, selection may shape not only whether virulence factors are expressed, but also when and how resources are allocated among them. These evolutionary trade-offs are further complicated by the need to coordinate virulence factor production among cells. This coordination challenge is particularly significant during the early colonization phase when the initial population size is small, making it difficult to both produce sufficient virulence factors and replicate quickly enough to overcome the host’s immune response (Waters and Bassler, 2005). Some microbes address this by differentiating into specialized cell types, as seen in *Salmonella enterica* (Waters and Bassler, 2005), while others rely on quorum sensing, a density-dependent cell-to-cell communication system. Quorum sensing enables bacteria to detect their population density by accumulating signaling molecules called autoinducers, which activate coordinated gene expression when they reach a critical concentration (De Kievit and Iglewski, 2000).

Importantly, quorum-sensing responses can vary smoothly with environmental density rather than operating as a simple ON/OFF switch, as shown in *Pseudomonas aeruginosa* (Rattray et al., 2022). Studies have shown that the optimal response to quorum-sensing signals varies across host environments and pathogen group size, which indicates that QS regulation depends on ecological context (Zhou et al., 2020). QS also regulates a wide range of virulence traits, including factors involved in immune evasion, tissue damage, biofilm formation, and host colonization, as illustrated by the examples summarized in Table 1. Although quorum sensing is known to regulate virulence, much less is known about how pathogens allocate resources among different QS-controlled virulence functions within the same infection. In particular, we do not know whether selection favors maximal expression of all virulence factors at once when cells reach a common threshold, or whether these investments should be decoupled depending on the magnitude and timing of the immune response itself. We hypothesize that variation in immune pressure can explain diversity in QS thresholds and the relative allocation to virulence factor types under QS control, since investment in damage and immune-suppressing virulence factors may create a trade off.

**Table 1:** Examples of QS - mediated regulation and regulatory diversity of immune - and damage - related virulence factors.

| **Pathogen** | **Natural host** | **QS System** | **Virulence factors** | **Immune Factors** | **Destructive Factors** | **Evidence of variation in QS threshold** | **Reference** |
|---|---|---|---|---|---|---|---|
| *Bacillus thuringiensis* | Insects | PapR-PlcR | Many (45+) | Metalloproteases (macrophage escape, degrade AMPs) | Proteases, hemolysins and phospholipases | Strains show substantial variation in the expression of PlcR during mid-log phase; correlated to virulence phenotypes | (Slamti et al., 2014; Zhu et al., 2015; Zhou et al., 2014) |
| *Staphylococcus aureus* | Mammals | Agr | Many | Protein A (prevents opsoniza-tion/phagocytosis) | Proteases, cytotoxic proteins (e.g. alpha-toxin (Hla), PSMs, PVL) | Strain variation in timing of Agr activation - Agr-IV strains activate Agr at the beginning of the exponential phase, while Agr-III activate it much later (late or post-exponential) | (Novick and Geisinger, 2008; Dunman et al., 2001; Jarraud et al., 2000) |
| *Salmonella enterica typhimurium* | Mammals | QseC/QseB; SdiA | Many | Intramacrophage survival (SPI-2) | Epithelial invasion (SPI-1) | Unknown | (Moreira et al., 2010) |
| *Streptococcus pyogenes* | Humans | Rgg2/3; RopB (PepR1); Sil (SIP) | SpeB, ifs, many others | Suppression of macrophage inflammatory pathways (Rgg2/3) | Proteolysis of host proteins (SpeB) | Unknown | (Do et al., 2019; Feldstein et al., 2025) |
| *Pseudomonas aeruginosa* | Broad host range (plants to humans) | PQS-PqsR,LasR-OdDHL, Rh1R/Rh1I/C4-HSL | lasA, toxA, aprA, rhlAB (among many others) | PQS-AHL interferes with cytokine production and T cell proliferation; aprA, rhlAB degrade complement and kill macrophages | Epithelial disruption, cell death (e.g. ExoU, ExoS/T, pyocyanin) | Chronic infection in the CF lung leads to diverse QS phenotypes | (Skinder-soe et al., 2009; Azimi et al., 2020; Lee and Zhang, 2015) |
| *Vibrio cholerae* | Humans, crus-taceans, molluscs | CqsS-CAI-1; LuxPQ-AI-2; HapR (output TF) | CT (ctxAB), TCP pilus, VPS, HapA, many others | Mucinase to penetrate barrier defenses; ToxT prevents IgA neutralization, peptidoglycan modification to prevent NOD-mediated detection | Cholera enterotoxin | Unknown | (Lenz et al., 2004; Azimi et al., 2020; Bielig et al., 2011; Hsiao et al., 2006) |
| *Photorhabdus luminescens* | Insects, nematodes | Al-2/LuxS | Many(300+) | Oxidative stress resistance | Hemolysins, toxins (Mcf, PirA, PirB) | Unknown | (Krin et al., 2006) |
| *Serratia marcescens* | Broad host range (humans, insects, plants) | Smal/SmaR | Many, including serralysin, ShlA hemolysin, and lipases | Prodigiosin | Cellulases, pectolytic enzymes (plants), Sh1A hemolysin and serralysin (humans) | Different strains use slightly different QS mechanisms (e.g. AI-2/LuxS might control prodigiosin and virulence in some) but have not been directly compared | (Zhou et al., 2019; Van Houdt et al., 2007) |
| *Erwinia carotovora* | Plants, insect, vectors | ExpI/ExpR (3-oxo-C6-HSL) | PCWDEs (pectate lyases, cellulases, polygalactur-onase) | Unknown | Plant cell wall degrading enzymes (PCWDEs), insect virulence (evf) | Unknown | (Vieira et al., 2020, 2023) |

In this study, we develop a mathematical model of within-host dynamics to explore how the immunological environment influences the optimal virulence strategies of an obligate-killer pathogen. Specifically, we examine how the optimal microbial density at which virulence factor production is triggered varies across immunological and ecological conditions, and identify the biological constraints, such as virulence costs and immune efficiency, that shape this variation. In addition, we determine how limited resources should be optimally allocated between host exploitation and immune suppression to promote pathogen persistence. Using a modified SEIR (Susceptible–Exposed–Infectious–Recovered) framework, we distinguish between an early exposed stage, when bacteria grow and interact with host immunity, and a final infectious stage, when fatal damage occurs and transmission begins. Finally, we evaluate three definitions of microbial fitness to examine how virulence cost, immune efficiency, and quorum-sensing timing shape the evolution of optimal virulence strategies.

## Methods

We developed a mathematical model to describe the within-host dynamics of infection that consists of a system of ordinary differential equations (ODEs). The model has six state variables: two bacterial compartments (*B_g_, B_v_*), two virulence factors (*V_D_, V_I_*), immune effectors (*I*), and host damage (*D*). Below we describe each in turn, then connect the within-host outcome to evolutionary fitness via a modified Susceptible-Exposed-Infectious (SEI) model.

### Bacterial dynamics

The bacterial population is divided into two compartments: nonvirulent bacteria *B_g_*, which do not produce virulence factors and initially dominate the infection, and virulent bacteria *B_v_*, which produce virulence factors.

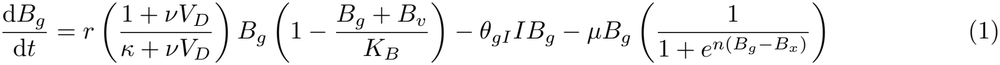

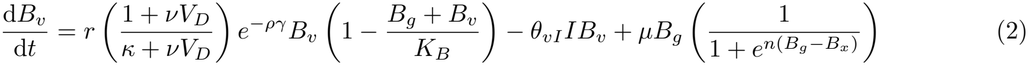

Both compartments grow at an intrinsic rate *r*. Growth is limited by access to host-derived resources through the term 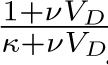, where *V_D_* is the density of virulence factors that cause direct damage to the host and release host resources in the process, *κ* is a cost of growing in a low nutrient environment, and *ν* is the efficiency by which virulence factors *V_D_* can increase the growth rate. Growth is also limited by a shared carrying capacity *K_B_*, reflecting the finite size of an insect/host cadaver or infected tissue compartment. This also imposes density dependence on the total bacterial population *B_g_* + *B_v_*.

Nonvirulent bacteria (eq. 1) are also cleared by host immune effectors *I* (the components of the immune system that act to neutralize or kill pathogens) at rate *θ_gI_* . As the nonvirulent population increases in density, some cells transition into a virulent state through a density-dependent quorum-sensing switch. This switch is modeled with a logistic function 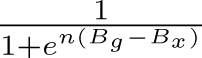, where *B_x_* is the quorum-sensing threshold (i.e., the inflection point) and *n* controls the steepness of the transition. The transition occurs at a maximum rate *µ*. The parameter *n* controls how sharply cells transition from the nonvirulent to the virulent state. Small values of *n* produce a more graded response, whereas large values generate a sharper, switch-like transition around the quorum-sensing threshold *B_x_*. Experimental studies have shown that quorum-sensing responses can vary from graded to strongly bimodal or switch-like across bacterial systems and environmental conditions (Rattray et al., 2022), suggesting that the sharpness of QS activation itself may be biologically variable. Virulent bacteria (eq. 2) also replicate but at a reduced rate *re^−ργ^* where *γ* is the virulence factor production rate and *ρ* scales the cost of virulence. These bacteria are cleared by immune effectors at a rate *θ_vI_* .

### Virulence factors

Virulent bacteria produce two types of virulence factors: destructive factors (*V_D_*; eq. 3), which cause direct damage to the host and enhance bacterial transmission, and immunosuppressive factors (*V_I_* ; eq. 4), which reduce the effectiveness of the host immune system but do not directly damage the host.

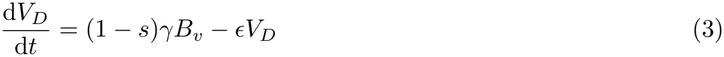

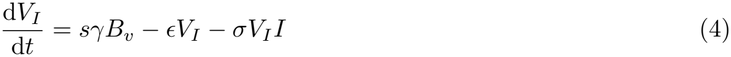

The total production rate of virulence factors is the virulence factor production rate *γ* times the virulent bacterial density *B_v_*, with fraction *s* allocated to *V_I_* and the remaining fraction 1 *− s* allocated to *V_D_*. These factors decay at a constant rate *ɛ*. *V_I_* is degraded at a rate *σ* when suppressing host immunity through interaction with immune effectors.

### Immune response

The induction rate of host immunity effector molecules *I* is given by

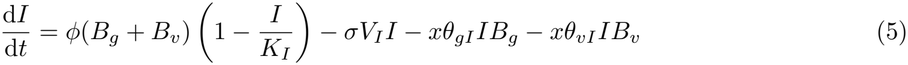

*I* increases in proportion to total bacterial density *B_g_* + *B_v_*, as bacteria interact with abundant host immune cells, following a saturating logistic function with induction rate *ϕ* and carrying capacity *K_I_* . Immune effectors are degraded by interaction with immunosuppressive virulence factors at rate *σV_I_ I* and through killing nonvirulent and virulent bacteria at rates *xθ_gI_ IB_g_* and *xθ_vI_ IB_v_* respectively. Here, *x* is an efficiency coefficient representing how effective a single immune molecule is at neutralizing bacteria.

### Host damage

Finally, host damage *D* accumulates from both the destructive virulence factors and the immune response itself.

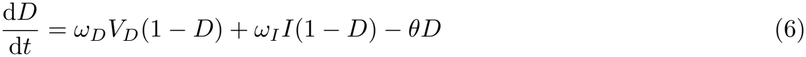

The damage increases at a rate *ω_D_V_D_* due to bacterial destructive virulence factors and at a rate *ω_I_ I* due to immunopathology. We assume damage is normalized between 0 and 1, representing the spectrum from no damage to total tissue breakdown. The damage terms scale as *D*(1 *− D*), which is similar in form to logistic growth with a carrying capacity of 1, reflecting that damage slows down as it gets closer to the maximum possible level. The host is capable of repairing some damage, modeled by a linear recovery term *θD*. For obligate killer pathogens, damage accumulation is essential for transmission because the pathogen often must kill the host to complete its life cycle and release progeny. Therefore, reaching sufficient damage levels is a prerequisite for pathogen fitness. We assume the host dies when damage exceeds a threshold value of damage that we set as *D* = 0.85 for this study. All the parameters and their default values are listed in Table 2.

**Table 2:** Default and range of parameter values used in the model. Here dashes indicate parameters without fixed values. The values of *β*, *τ* , and *d* are determined by the within-host model: *β* is proportional to the microbial density, *τ* is the time to host death from initial infection, and *d* = 1*/τ* . The parameters *δ* and *α* are examined under different limiting conditions rather than assigned fixed values (see section ”Between-host transmission and microbial fitness”)

| Parameter | Description | Values |
|---|---|---|
| *r* | growth rate of bacteria | 1 |
| *ν* | nutrient efficiency | 0.05 |
| *κ* | growth rate cost under low nutrients | 2 |
| *μ* | conversion rate of *B<sub>g</sub>* into *B<sub>v</sub>* | 1 |
| *θ<sub>gI</sub>* | rate of *B<sub>g</sub>* killing by immunity | 0.0025 |
| *θ<sub>vI</sub>* | rate of *B<sub>v</sub>* killing by immunity | 0.0025 |
| *γ* | rate of virulence factor production by *B<sub>v</sub>* | 1.5 |
| *σ* | rate at which *V<sub>I</sub>* and *I* are used up in their interac-tions (assumes 1:1) | 1.5 |
| *ϵ* | rate of background virulence factor decay | 0.1 |
| *ϕ* | rate of immune molecule production | 0.5 |
| *ω<sub>D</sub>* | rate of damage per destructive virulence factor | 0.001 |
| *ω<sub>I</sub>* | rate of damage per immune molecule | 0.0001 |
| *θ* | rate at which damage is healed | 0.03 |
| *ρ* | inhibition coefficient for inhibition of bacterial growth by virulence factor production | (0.01, 0.1, 1) |
| *n* | steepness of the transition from *B<sub>g</sub>* − − > *B<sub>v</sub>* | -0.005 |
| *B<sub>x</sub>* | inflection point of *B<sub>g</sub>* − − > *B<sub>v</sub>* transition (quorum-sensing threshold) | (100-5000) |
| *s* | fraction of immunosuppression | (0-1) |
| *x* | coefficient for immune molecule destruction relative to *θ<sub>gI</sub>* or *θ<sub>vI</sub>* | (0.1-1) |
| *K<sub>B</sub>* | carrying capacity of bacteria | 50000 |
| *K<sub>I</sub>* | carrying capacity of immunity | 1000 |
| *δ* | background mortality rate (death not caused by in-fection) | - |
| *d* | rate at which infection kills the host | - |
| *α* | degradation rate of infectious cadavers | - |
| *β* | transmission rate of the microbes | - |
| *τ* | time to host death | - |

To investigate how quorum sensing interacts with the immune environment to shape infection dynamics, we focused on four key parameters: first, the quorum sensing density inflection point *B_x_*, which determines the bacterial density required to trigger significant virulence activation; second, the cost of virulence factor production *ρ*, since producing virulence factors can slow down bacterial growth; third, the efficiency of immune molecules *x*, which influences how effectively the immune system kills bacteria; and finally, the fraction of virulence investment devoted to immunosuppression *s*, which shapes whether bacteria prioritize evading the immune system or directly damaging the host. We assume that the virulence factor cost *ρ* and immune efficiency *x* are fixed by constraints on the physiology of the microbe and by slow generation time of the host relative to the microcrobe. In contrast, we assume that the quorum sensing threshold *B_x_* and immunosuppression fraction *s* more labile and can evolve as traits expressed by the microbe.

### Between-host transmission and microbial fitness

Equations (1)–(6) describe the dynamics of bacterial infection within a single host. Evolutionary success, however, is not determined within just one host but by how efficiently the pathogen spreads between hosts. To understand how natural selection acts on bacterial traits that shape the within-host dynamics, we connect the within-host model to a population-level transmission model from which we can calculate a measure of bacterial evolutionary fitness. In epidemiological theory, parasite fitness is often quantified by the basic reproductive number, *R*_0_ (Anderson and May, 1991), which is defined as the number of new infected individuals produced by a single infected individual in a completely susceptible or uninfected population. A pathogen with an *R*_0_ *>* 1 is expected to initially spread in a population, whereas with *R*_0_ *<* 1, it is expected to become extinct. The basic reproductive number can be written as (Diekmann et al., 2013, eq. 1.1)

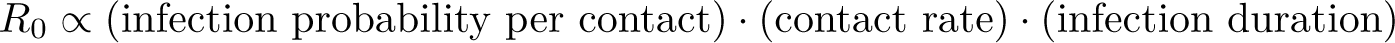

Because our pathogen is an obligate killer, an infected host can transmit only after it dies, and there is no route back to a susceptible or recovered state. The appropriate compartmental structure is therefore a SEI model, which is the familiar SEIR framework without a recovery class. We interpret the compartments to match obligate-killer biology: the exposed compartment *E* tracks the living infected hosts in which bacteria grow, activate quorum sensing, and interact with the host immune system; and compartment *I* contains infectious cadavers, which are dead hosts in which bacteria and spores persist and are capable of infecting susceptible hosts. The ODEs for our obligate-killer SEI model are:

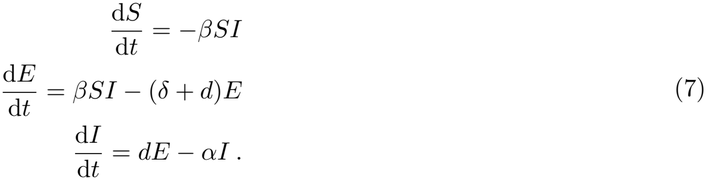

Contacts between susceptible hosts in *S* and infectious cadavers in *I* result in transmission of the microbe at a rate of *β*. A living infected host can die either due to the background mortality rate *δ*, in which case it does not become an infectious cadaver, or it can be killed by the infection at rate *d* and converted into a cadaver in compartment *I*. The cadaver in *I* then degrades into something no longer infectious at rate *α* through some combination of death of the microbes and decomposition, scavenging, or cannibalism of the cadaver itself. Because the cadaver is already dead, background mortality *δ* does not apply to it.

The reproductive number *R*_0_ for the obligate-killer SEI model (eq. 7) is

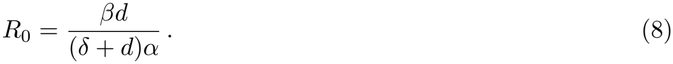

The term 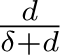 is the fraction of infected hosts that survive background mortality long enough to be killed by the infection and become infectious cadavers, and 1*/α* is the mean duration a cadaver remains infectious. If the host survives it’s infection (i.e., host damage *D* never reached the death threshold 0.85), we assume that parasite fitness *R*_0_ is zero since bacteria remain trapped and cannot transmit to a new host. When the host dies, the bacterial density *B* at the time of host death should be correlated with the number of infectious microbes released and thus correlated to the chance that a susceptible individual becomes infected when it comes into contact with the dying host or infectious cadaver. In order to capture this relationship, we set *β* = *B*. The within-host model also gives us the time it takes the host to reach the fatal damage threshold, which we call *τ* . The host death rate *d* is then simply the reciprocal of *τ* (*d* = 1*/τ*). Substituting these relationships into equation (8) yields

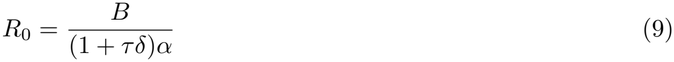

Equation (9) tells us that microbial fitness depends on the cadaver’s spore density *B*, the time to kill the host *τ* , host background mortality *δ*, and cadaver degradation rate *α*. Which of these actually drives fitness depends on the ecological setting. We consider three biologically distinct cases, based on two questions: is background mortality low or high; and, if it is low, does killing the host quickly reduce cadaver quality? Each case simplifies equation (9) into a different simple fitness proxy.

### **(i)** Low host background mortality, degradation independent of killing time

Assume that infected hosts *E* survive long enough for the infection to kill them (*δτ <<* 1), so background mortality rarely interrupts transmission. We also assume that the cadaver’s decay rate does not depend on how quickly the host was killed. Under these assumptions, fitness depends only on the number of bacteria present at death, *B*.

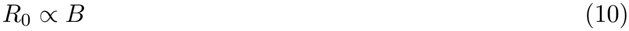

### **(ii)** Low host background mortality, degradation depends on killing time

Assuming that background mortality is still low (*δτ <<* 1), suppose that killing the host more quickly produces a cadaver that decays more quickly. When the hosts dies more quickly, tissue damage accumulates faster, and this this could be mean that decay of tissues after death is accelerated. We capture this by assuming that the cadaver’s infectious lifetime, 1*/α*, is proportional to the time the bacteria spent growing inside the host before killing it or *τ* = 1*/α*. Substituting this in equation (9) yields

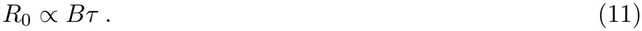

In this case, fitness depends positively on both spore density *B* and infection duration *τ* . Killing the host too early in this scenario can reduce microbial fitness by either lowering microbial density or decreasing the time cadavers are available for transmission.

### **(iii)** High host background mortality

When the background mortality rate is high (*δτ >>* 1), the host may die from predation or other causes before the infection can finish. The longer the pathogen waits to kill the host, the greater the chance that the host dies without producing a useful cadaver. In this limit, fitness depends on how quickly the pathogen can produce an infectious cadaver. Here, fitness now becomes proportional to the rate of infectious microbe production rather than its final density:

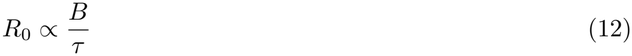

Our three measures of microbial fitness are therefore: (i) microbial density at host death, *B*, when baseline mortality is low and cadaver degradation is independent of the killing rate; (ii) microbial density times latency period, *Bτ* , when baseline mortality is low and faster killing yields a lower-quality, faster-degrading cadaver; and (iii) microbial density per unit infection time, *B/τ* , when baseline mortality is high.

### Numerical methods

All numerical analyses were conducted in the Julia language using the DifferentialEquations.jl (Rackauckas and Nie, 2017) package to solve our system of ODEs. The ODEs are solved from time *t* = 0 to *t* = *τ* where *τ* is the time at which the host damage reaches the threshold of 0.85 (*D*(*τ*) = 0.85), which we interpret as the point of host death. At host death, the host moves from compartment *E* to compartment *I* in the SEI model where the infectious cadaver can infect susceptible hosts. Microbial fitness *R*_0_ is evaluated using the three alternative measures described above. Conversely, if *D* never reaches 0.85, the host survives, and bacterial fitness is considered to be zero. To distinguish between scenarios where the host survived (i.e., host damage *D* never exceeded the death threshold of 0.85) and scenarios with low microbial production, we recorded cases where the host survived using ‘NaN’ values instead of zero. This ensures that survival areas in the parameter space can be visually distinguished from regions with very low microbial density.

## Results

### Time dynamics

In order to succinctly describe the dynamics of the model, our results below focus on four combinations of our non-evolving parameters virulence factor cost *ρ* and immune efficiency *x*: low cost *ρ* = 0.01 and inefficient immunity *x* = 1, high cost *ρ* = 1 and inefficient immunity *x* = 1, low cost *ρ* = 0.01 and efficient immunity *x* = 0.1, and high cost *ρ* = 1 and efficient immunity *x* = 0.1. We first examine the time series dynamics for different values of immunosuppression allocation *s* and QS threshold *B_x_* under the four combinations of virulence cost and immune efficiency (Figures 1–4). Each panel shows an infection starting from the same inoculum, and differences between panels show how *B_x_* (when virulence turns on) and *s* (virulence factor skew) shape bacterial growth, immunity, and damage over time. All infections follow the same general sequence. The inoculum consists only of nonvirulent bacteria, no virulence factors are present initially, and the population of nonvirulent bacteria grows by replication until it reaches the quorum-sensing threshold *B_x_*. Once *B_g_* crosses *B_x_*, nonvirulent microbes begin converting to the virulent state, and virulent bacteria start producing virulence factors. These factors, together with the immune response, drive the accumulation of the host damage *D* until it reaches the lethal threshold at time *τ* or the host survives. In all time series we plot the full interval *t ∈* [0, 100], including the period after host death. Although the trajectories beyond (*τ*) have no biological meaning, since the infection ends at (*τ*) and fitness is evaluated at that time, showing the full interval helps us illustrate how the damage curve would continue to evolve. The vertical line in each panel indicates the time (*τ*) at which damage reaches the lethal threshold (*D* = 0.85). Plotting the full time interval also shows how the choice of lethal damage threshold affects host survival. In figure 4), host damage rises slightly above *D* = 0.85 before declining as the immune system clears the bacteria and virulence factors decay. This suggests that if the host death threshold were set higher than *D* = 0.85, the host might survive throughout the simulated period without changing the infection dynamics.

**Figure 1:**
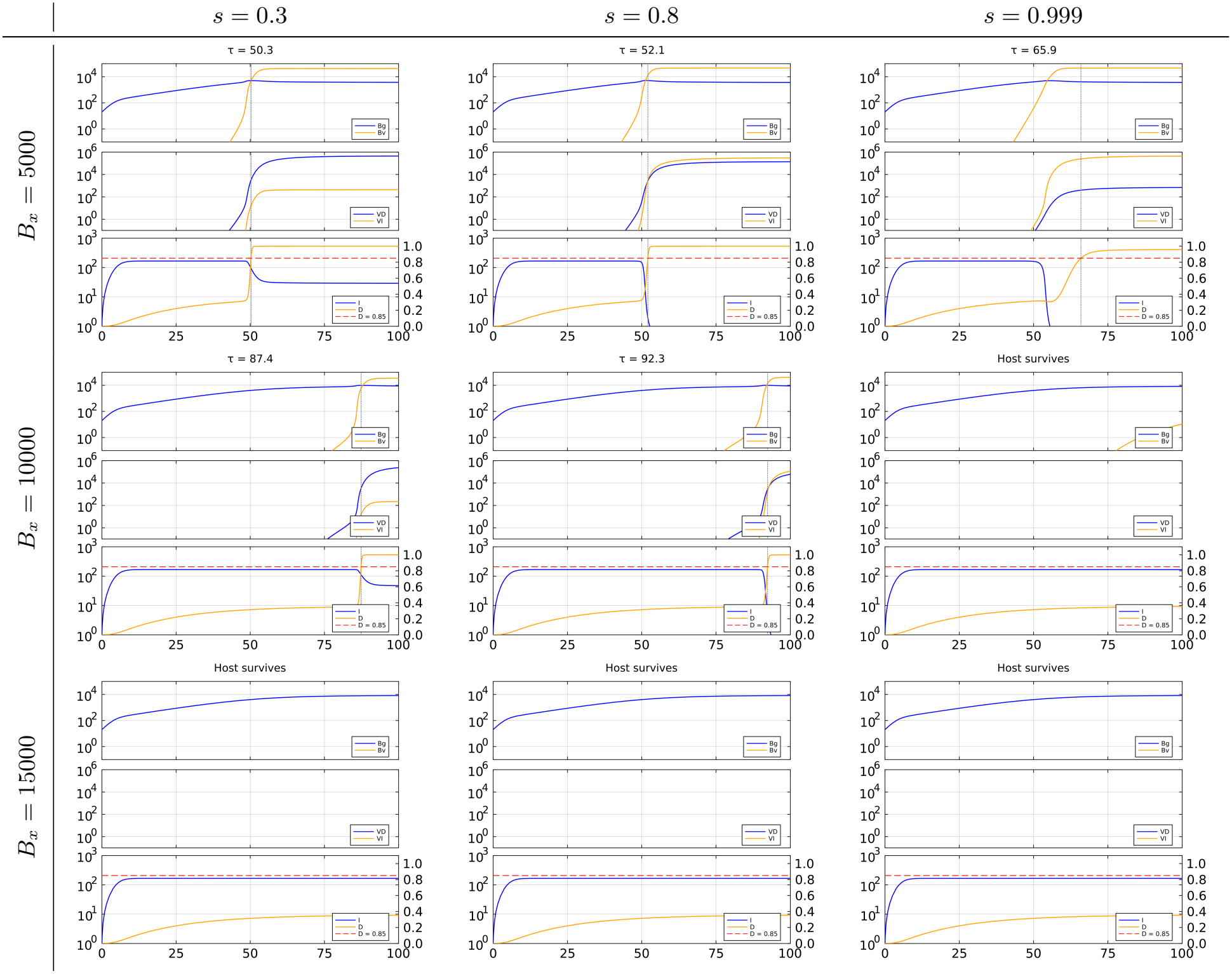
Within-host dynamics under low virulence cost and inefficient immunity (*ρ* = 0.01*, x* = 1). Columns show increasing allocation to immunosuppression (*s* = 0.3, 0.8, 0.999) and rows show increasing quorum-sensing threshold (*B_x_* = 5000, 10000, 15000). Each panel contains three plots: bacterial densities at top (*B_g_, B_v_*), virulence factors (*V_D_, V_I_*) in the middle, and immune effectors (*I*, blue, left axis, log10 scale) and host damage (*D*, orange, right axis, linear scale) on the bottom. The red dashed line indicates the lethal damage threshold (*D* = 0.85). The time to host death (*τ*) is defined as the moment when *D* first reaches 0.85, which is marked by the gray dotted vertical line. If *D* never reaches the threshold within the simulation, the cell is labeled as “Host survives”. All simulations begin with the same initial population of nonvirulent bacteria, and all other parameters are set to their default values (Table 2).

**Figure 2:**
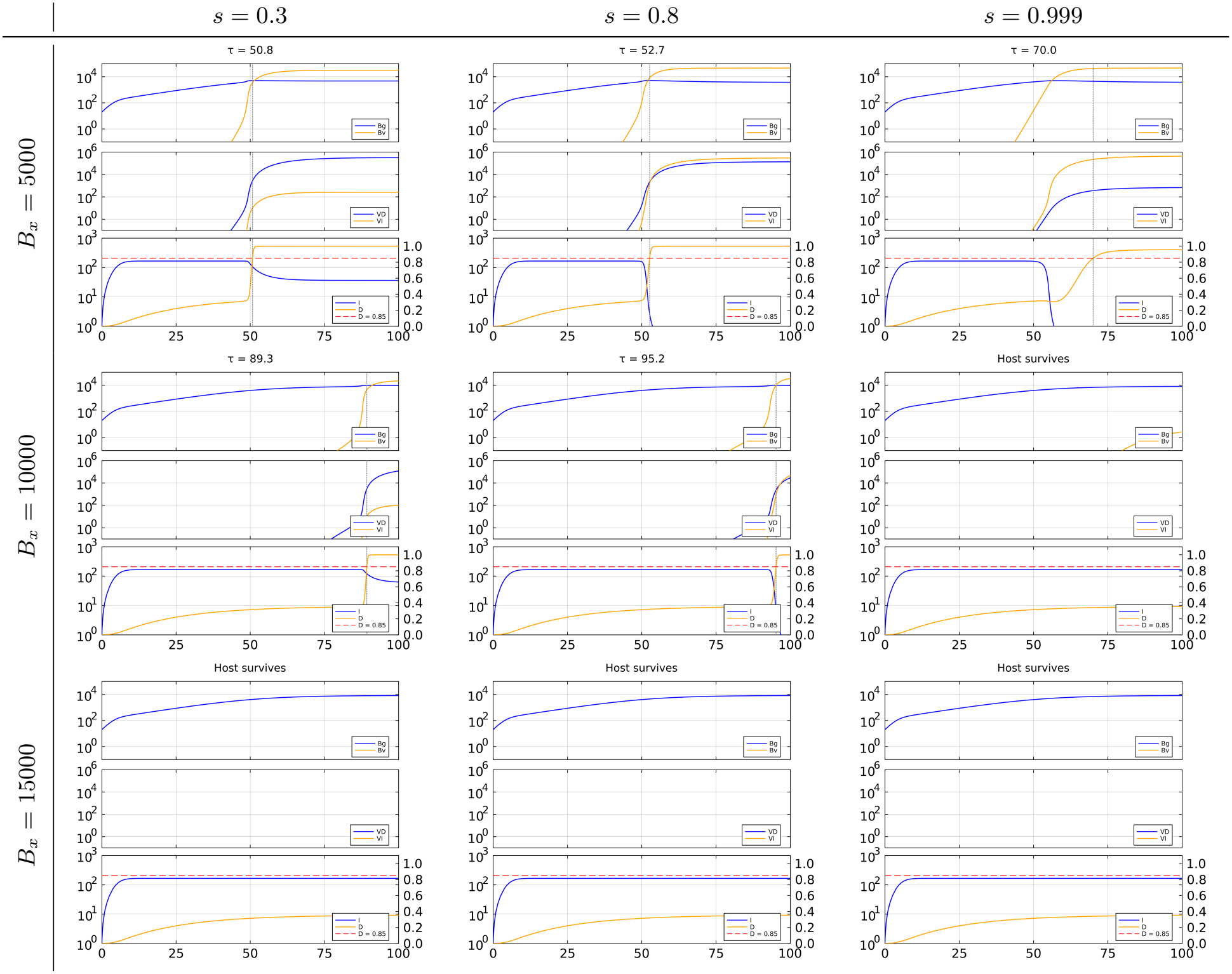
Within-host dynamics under high virulence cost and inefficient immunity (*ρ* = 1*, x* = 1). The panel and plot layout and annotations follow Figure 1. Increasing the cost has a little effect on the time of host death.

**Figure 3:**
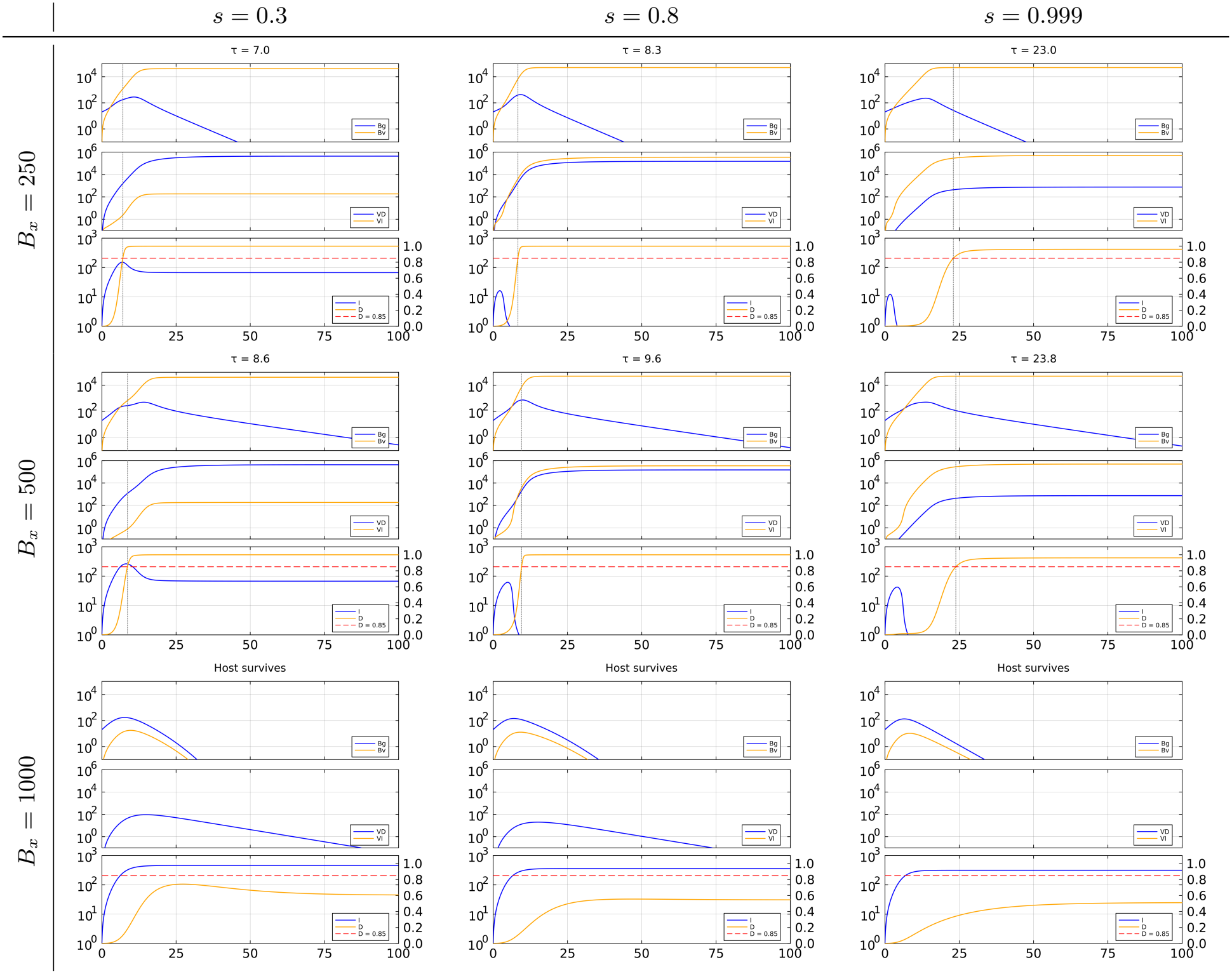
Within-host dynamics under low virulence cost and efficient immunity (*ρ* = 0.01*, x* = 0.1). The panel layout and annotations follow Figure 1, with rows corresponding to *B_x_* = 250, 500, 1000. Lower virulence cost and stronger immunity reduce the quorum-sensing thresholds required for host killing and lead to shorter times to host death *τ* compared to Figures 1 and 2.

**Figure 4:**
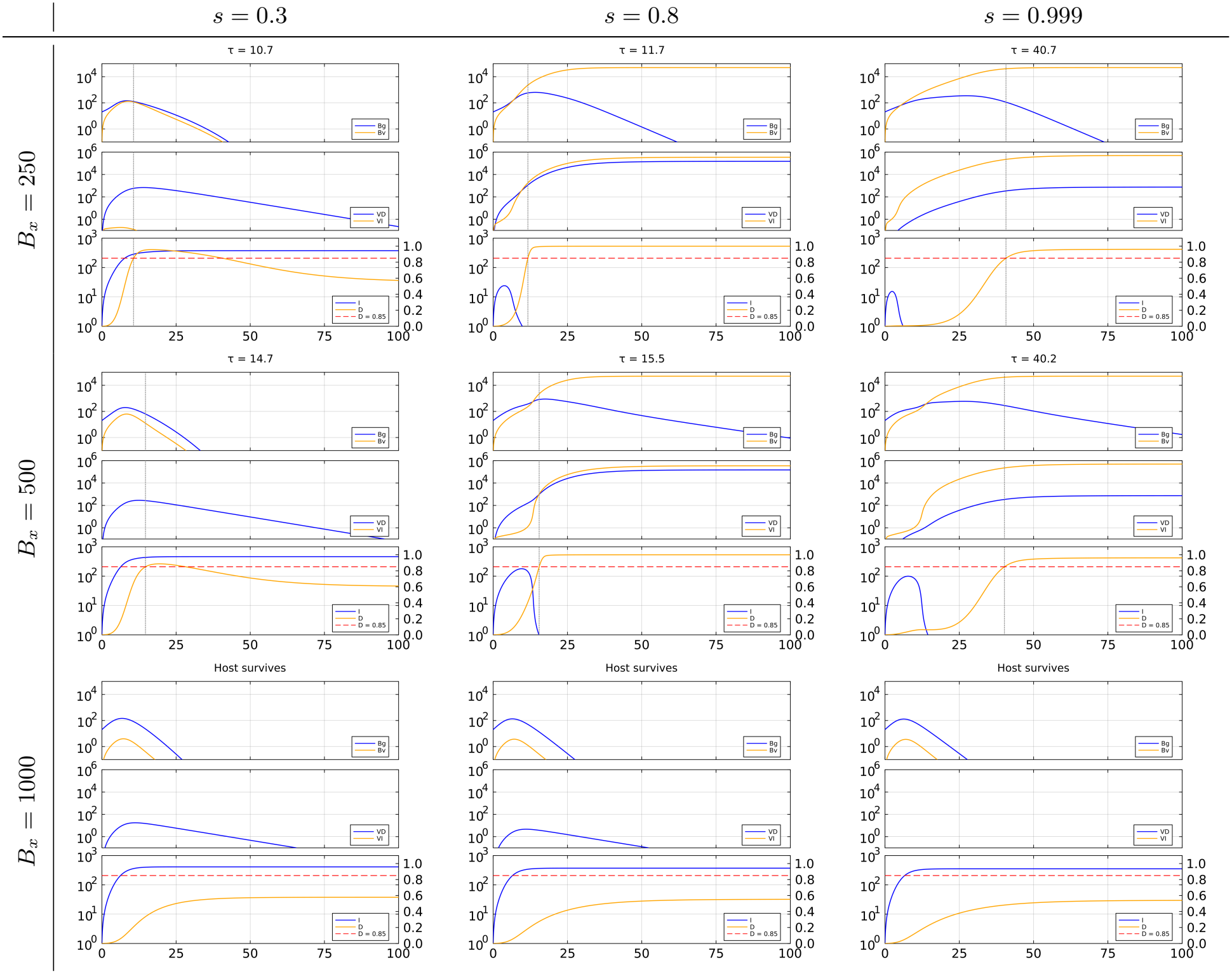
Within-host dynamics under high virulence cost and efficient immunity (*ρ* = 1*, x* = 0.1). The panel layout and annotations follow Figure 3. Under efficient immunity, the high virulence cost and immunosuppression interact to further delay the host death compared to the case of low cost, and at high *s*, the host may survive. One thing to notice is that for *B_x_* = 250, 500 and *s* = 0.3 the host dies at *τ* = 10.7 and *τ* = 14.7 respectively when damage(*D*) first reaches the lethal threshold of 0.85 (red dashed line). Although damage decreases afterward as immunity clears the bacteria and virulence factors decay, but that does not mean that the host is recovered. The host is still considered dead because the lethal threshold has already been reached.

### Effect of quorum sensing threshold *B_x_*

*B_x_* controls when the infection turns on virulence. At low *B_X_* , quorum sensing activates early, damage and and immune suppression virulence factors appear quickly, and damage begins accumulating soon after infection. As *B_x_* increases, bacteria must reach a higher density before switching to the virulent state, so virulence factor production begins later and the time to host death, *τ* becomes longer (*s* = 0.3 and *s* = 0.8 in Figures 1–4). When *B_x_* exceeds the maximum density the bacterial population can attain, the quorum-sensing switch is never triggered (Figures 1 and 2). *B_g_* grows to a high plateau while *B_v_* remains essentially zero; *V_D_* and *V_I_* stay negligible because *B_v_* microbes are never produced. Consequently, the immune response rises to a peak and remains flat, damage increases slowly due to immunopathology, and the host survives as damage never approaches the lethal threshold of *D* = 0.85. This is not a case of virulence being too weak or too late, but of virulence never being expressed at all.

### Effect of the allocation to immunosuppression *s*

While *B_x_* controls when virulence begins, *s* controls what kind of virulence factor is produced. Increasing *s* shifts investment from destructive factors *V_D_* toward immunosuppressive factors *V_I_* . Because host damage comes from both bacterial damage and the immune response, this shift slows the buildup of damage and increases *τ* (see first and second rows in Figures 1 and 2). The shape of the damage trajectory changes as well. At low *s*, damage rises abruptly once virulence activates, while at high *s*, damage increases more gradually. Importantly, higher *s* can help the bacteria even as it delays host death. Stronger immune suppression reduces clearance, so virulent bacteria reach higher densities and persist longer.

### Effect of immune efficiency and virulence cost

The patterns described above hold across all four regimes, but their magnitude depends on immune efficiency and virulence cost. Immune efficiency has a strong effect on the range of parameters where the pathogen can successfully kill the host and transmit to a new host. Under inefficient immunity (Figures 1 and 2), the pathogen can wait some time to start producing the virulence factor, and the host could still be killed. For example, the pathogen kills the host on timescales of *τ ≈* 80 *−* 90 even with the quorum sensing threshold requiring the nonvirulent microbe reaches a substantial fraction of its carrying capacity *K_B_* (e.g., *B_x_* = 10000). Under efficient immunity (Figures 3 and 4), the pathogen can kill the host only at much smaller quorum sensing thresholds (e.g., *B_x_* = 500 results in host death but *B_x_* = 1000 does not) and the timescale for host death is shorter (*τ ≈* 8 *−* 40).

Virulence cost also affects host death time and immune suppression. Under efficient immunity (Figures 3 and 4), higher virulence cost (Figure 4) delays host death (increases *τ*) across all allocation values, with the largest effect occurring at high *s*. This may be because the higher cost slows bacterial growth, while a greater allocation to immunosuppression reduces investment in destructive factors, allowing host damage to accumulate more slowly. Virulence cost also affects the immune response. At low *s*, bacteria accumulate more immunosuppressive factors under low virulence cost than under high cost, particularly at lower quorum-sensing thresholds. However, despite this difference, the immune response remains relatively high under both cost regimes. At higher *s*, the immune response declines sharply under both low and high cost conditions when the quorum-sensing threshold is sufficiently low. In contrast, at high quorum-sensing thresholds, the immune response remains strong and the host survives regardless of virulence cost or allocation.

### Fitness landscapes for *B_x_* and *s*

The time-dynamics results show how immunosuppression (*s*) and the quorum-sensing threshold (*B_x_*) jointly shape bacterial growth, immune evasion, and the timing of host death. To generalize these patterns, we evaluate fitness across the full (*s, B_x_*) space using the three measures defined in the Methods (eqs. 10–12), under the values of virulence cost and immune efficiency used above. For all values of virulence cost and immune efficiency, all three fitness landscapes share a common feature: high values of *B_x_* and *s* are cliff-edge thresholds above which fitness sharply drops to zero as a result of host damage not reaching the threshold necessary for host death and transmission of the bacteria.

The specific structure of the fitness landscape is largely set by the immune environment. When immunity is inefficient (*x* = 1, top rows of Figures 5–7), the immune system is too weak to clear them quickly. In this scenario, the threshold value of *B_x_* is on the order of the bacterial carrying capacity *K_B_*, which means that bacteria can delay quorum-sensing activation and grow to high densities before producing virulence factors.

**Figure 5:**
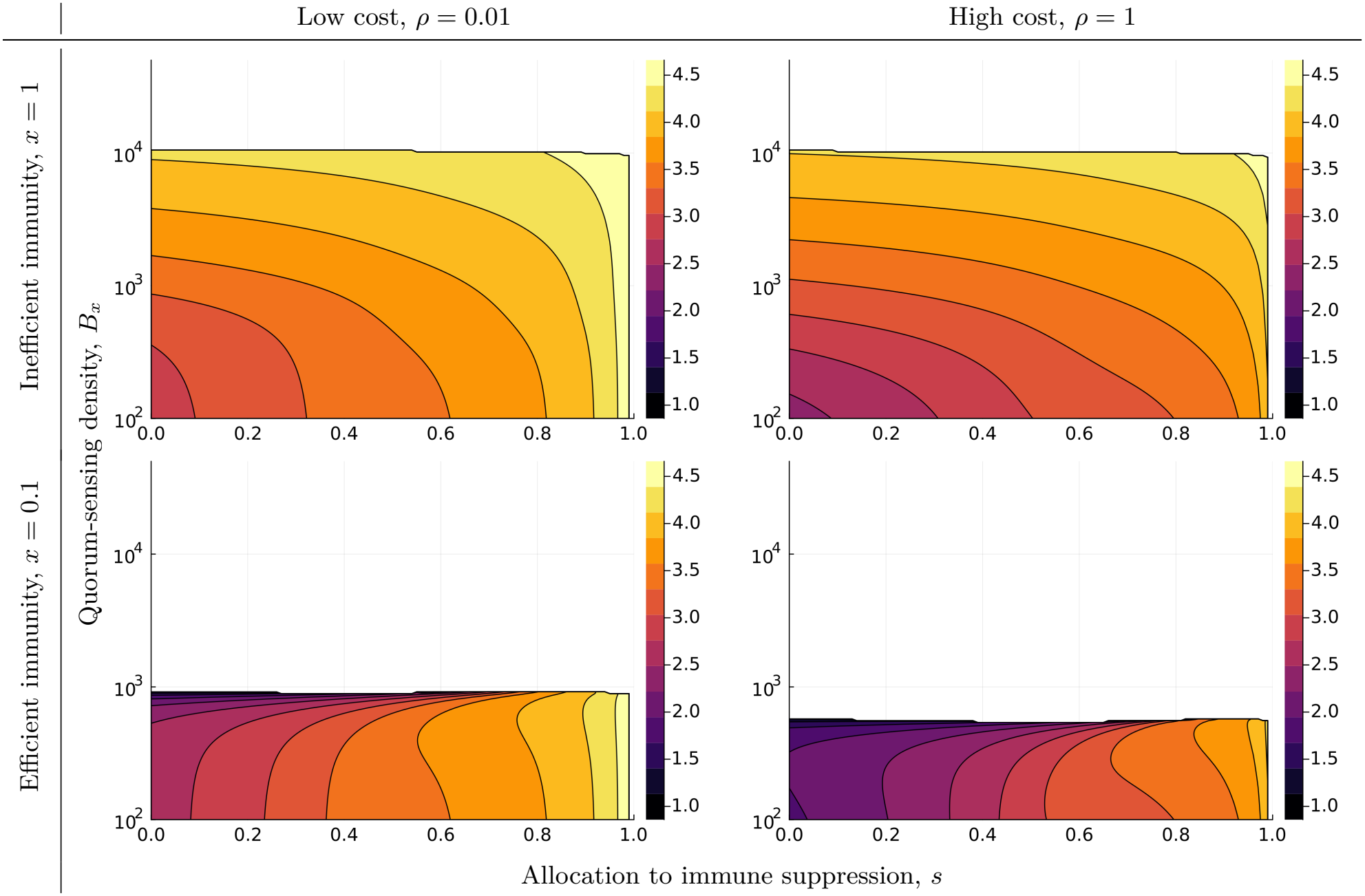
Fitness landscape assuming low host background mortality and degradation independent of killing time in the SEI model. Fitness is evaluated as the total bacterial density across the plane of immunosuppression allocation *s* and quorum sensing threshold *B_x_* (equation 10). Columns show low versus high virulence cost (*ρ* = 0.01*, ρ* = 1) and rows show inefficient versus efficient host immunity (*x* = 1*, x* = 0.1). Color indicates fitness on a base 10 logarithmic scale. White regions denote parameter combinations for which the host survives (*D* never reaches 0.85), where fitness is zero. Fitness is highest at high *B_x_* and high *s*, where delaying quorum-sensing activation allows bacteria to accumulate to high density before killing the host. All other parameters are at their default values (Table 2).

**Figure 6:**
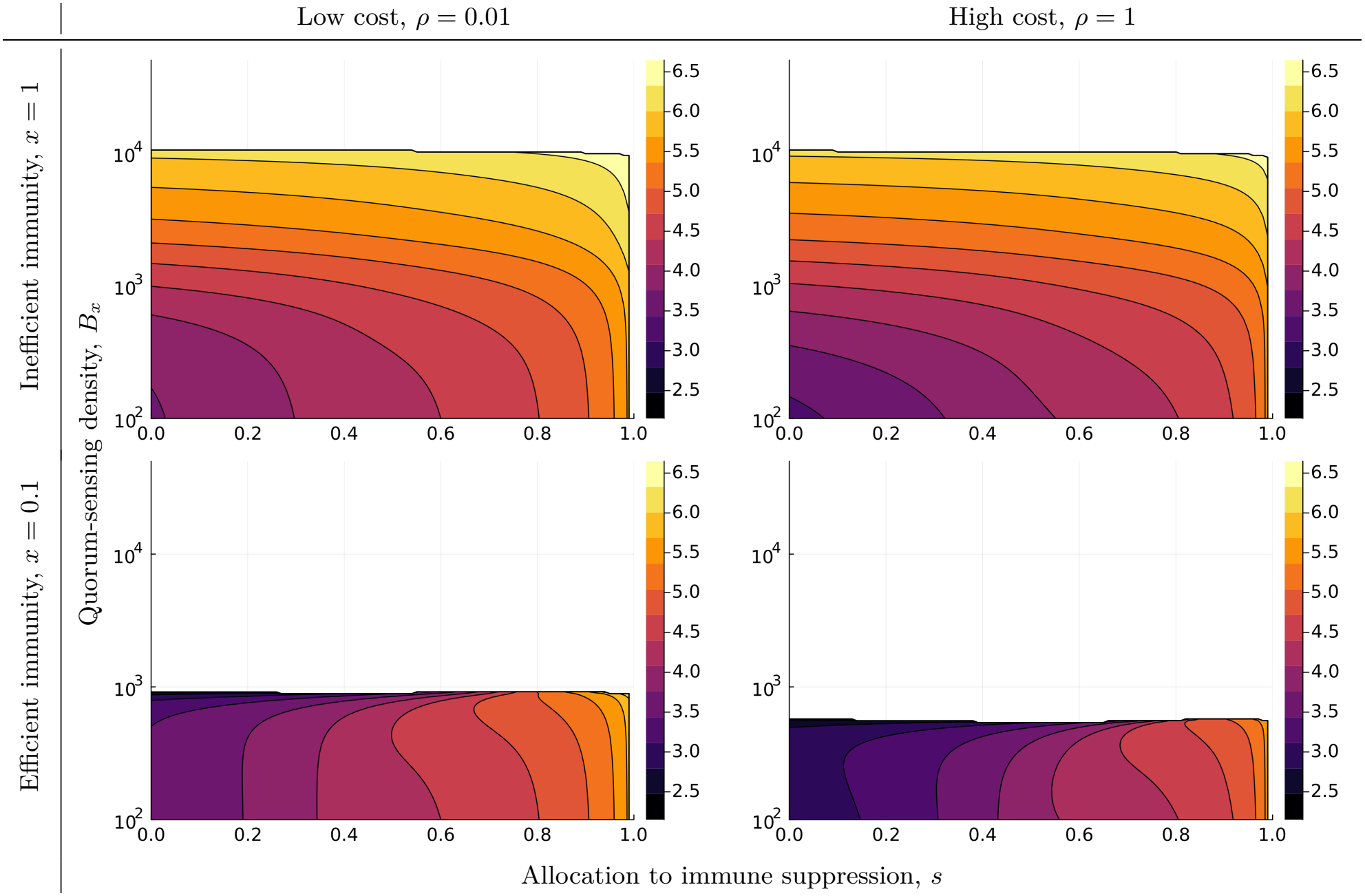
Fitness landscape for low host background mortality and degradation depends on killing time in the SEI model. Fitness is evaluated as the bacterial density at host death multiplied by the time *B* to host death *τ* (equation 11). Layout and annotations are the same as in Figure 5. Because prolonged infection is beneficial for microbial growth, fitness is highest at high *B_x_* and high *s*.

**Figure 7:**
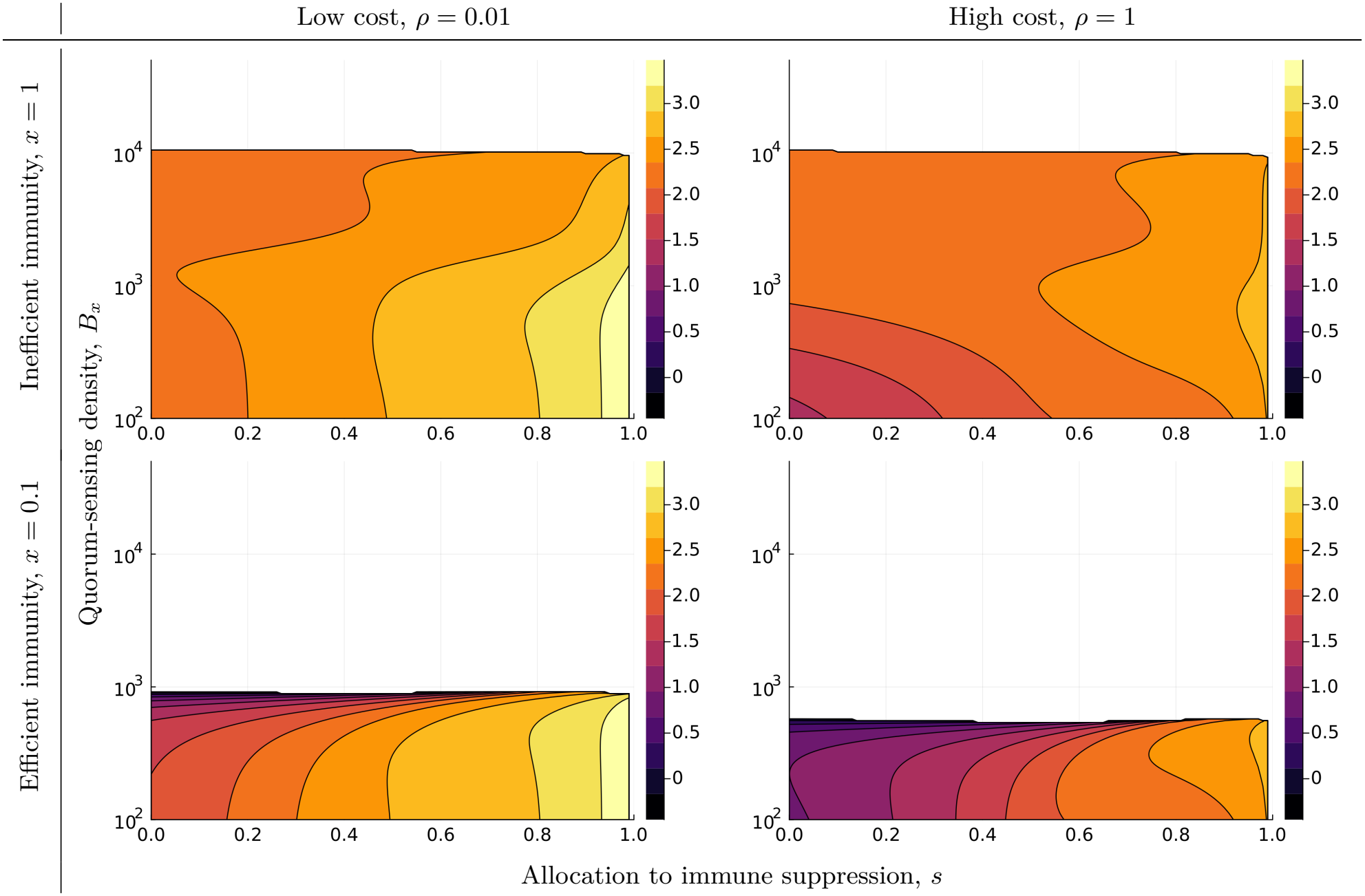
Fitness landscape for high background mortality in the SEI model. Fitness is evaluated as the bacterial density at host death *B* divided by the time to host death *τ* (equation 12). Layout and annotations are the same as in Figure 5. In contrast to the low background mortality cases, fitness peaks at lower *B_x_* and high *s*. Here, early quorum-sensing activation shortens *τ* and increases the production rate, while strong immunosuppression protects the small early-activating population from immune clearance.

In contrast, when immunity is efficient (*x* = 0.1, bottom rows of Figures 5–7), host immune effectors are durable and can suppress bacterial growth before populations can reach high density. In this environment, the threshold value of *B_x_* is an order of magnitude lower than in the inefficient immune environment case since delaying QS activation almost guarantees the population will be cleared before virulence factors are expressed. In contrast, virulence cost has much less impact on the shape of the fitness landscape. High virulence cost tends to reduce fitness across the range of *B_x_* and *s* values, and the *B_x_* range where the microbe can successfully kill the host is narrowed when the immune system is efficient.

Across all three fitness measures, fitness increases with immunosuppression *s* but exhibits a cliff edge near a threshold of *s* = 1 where fitness sharply drop to zero since too few destructive factors are produced and host damage never reaches the lethal threshold required for bacterial transmission to occur. This scenario reflects that the benefits of immunosuppression in delaying host death must be balanced with sufficient destructive activity to ensure bacterial transmission. Allocating all resources to immunosuppression enhances bacterial growth but prevents host death and transmission, whereas excessive destruction leads to early host mortality, which reduces overall microbial fitness.

The above patterns highlight how selective pressures from the host immune system and the metabolic cost of virulence combine to create a very constrained set of successful strategies, forcing pathogens to coordinate growth, QS timing, and virulence investment to maximize fitness. However, there are some notable differences between the different measures of fitness in equations (10)–(12). We describe them below.

### **(i)** Low host background mortality, degradation independent of killing time

Under this measure in equation (10), fitness depends only on the final bacterial density when the host dies (see Figure 5). When immunity is inefficient, fitness is an increasing function of *B_x_* until it reaches the cliff edge where fitness drops to zero. Given that fitness also increases with *s*, bacterial evolution under these conditions should lead to high values of *B_x_* and *s* close to the cliff edge of the fitness landscape. For the case of efficient immunity, low values of *B_x_* yield peak fitness for low *s* and high values of *B_x_* yield peak fitness for high *s*; nevertheless, on this landscape would still eventually lead to high values of *B_x_* and *s* close to the cliff edge.

### **(ii)** Low host background mortality, degradation depends on killing time

The fitness measure in this scenario, equation (11), is proportional to microbial density times infection duration. The resulting fitness landscape in Figure 6 is very similar to the case above in Figure 5. The optimum therefore occurs at high *B_x_* and high *s*, favoring delayed QS activation and prolonged persistence within the host. This again highlights the location of the optimum near the cliff-edge of the fitness landscape where microbial survival relies on precisely balanced combinations of QS thresholds and immune suppression.

### **(iii)** High host background mortality

In this scenario, the fitness measure (equation 12) favors bacteria that are produced quickly, so fitness is highest when the host dies early and/or the bacterial density is high. In contrast to the low host background mortality case, the optimum appears as a peak at lower quorum-sensing thresholds (Figure 7). A lower *B_x_* triggers virulence earlier, which shortens *τ* ; because *τ* divides density, this early killing increases fitness in this scenario. However, early activation is only successful when immunosuppression is also high enough to prevent immune clearance. Strong immunosuppression allows the early-activating population to survive and keep growing even as it kills the host. When virulence cost is higher, growth slows, and the high-fitness region becomes smaller.

### Temporal and fitness dynamics in the presence of an initial virulent population

In our results so far, infections begin with only nonvirulent bacteria, which means virulence factor production only occurs when the nonvirulent bacterial population growth large enough relative to the quorum-sensing threshold *B_x_* to trigger nonvirulent bacteria converting to the virulence production state. However, the bacterial inoculum may include some virulent bacteria and thus virulence factors may be produced early in the infection. In order to assess the impact of even a small inoculum of virulent bacteria, we repeated the analysis with a single virulent cell present initially (*B_v_* = 1). Results for the fitness function *R*_0_ ∝ *B* (equation 10) are in Figure 8. Many of the qualitative effects of the immunosuppression allocation *s* and the quorum-sensing threshold *B_x_* are unchanged from the *B_v_* = 0 case. Microbial fitness is higher when they invest more in immunosuppression.

**Figure 8:**
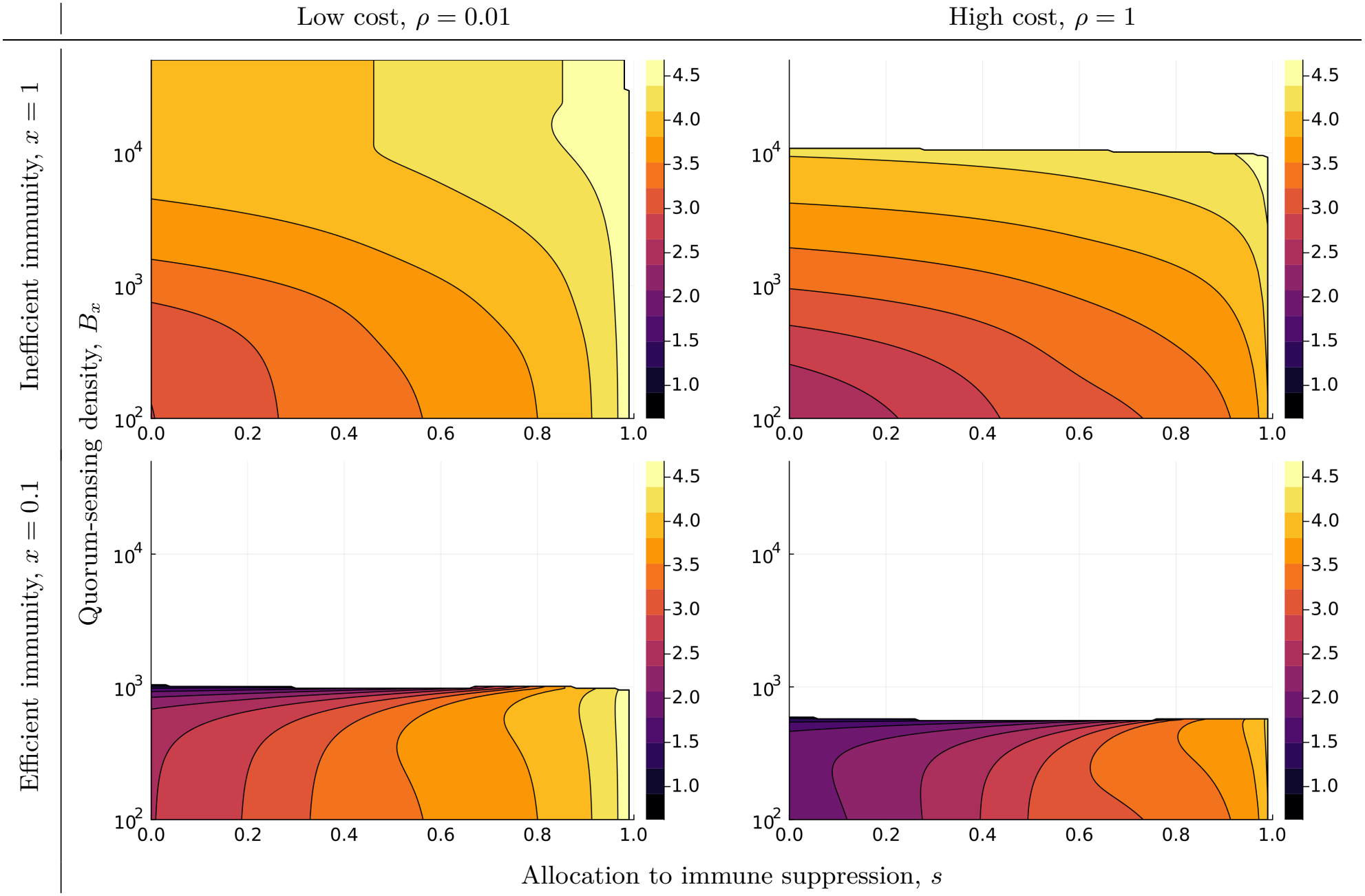
Fitness landscape with an initial virulent population (*B_v_* = 1). Fitness measured as bacterial density at host death (*B*) across the immunosuppression allocation *s* (x-axis) and quorum-sensing threshold *B_x_* (y-axis, log scale), for all four combinations of virulence cost (columns: low, *ρ* = 0.01; high, *ρ* = 1) and immune efficiency (rows: inefficient, *x* = 1; efficient, *x* = 0.1). Color indicates fitness on a logarithmic scale. Brighter color indicates maximum microbial density and white regions denote host survival (fitness zero). All other parameters at default values (Table 2)

The initial virulent population altered the outcome in only one regime: low virulence cost and inefficient immunity. The initial *B_v_* population grows and provides virulence factors early in the infection. When virulence factors are inexpensive and immunity is inefficient, the population of *B_v_* that grows from this initial inoculum (*B_v_* = 1) can by itself generate enough virulence factors to suppress host immunity and cause the damage required to kill the host. Because the bacteria never need to reach the QS threshold, *B_x_* can be very large and the region of high fitness becomes much larger at high *B_x_*. In the other three regimes (high virulence cost or efficient immunity), the initial virulent population has little effect. When virulence is costly, the initial population grows too slowly to matter. When immunity is efficient, it is cleared before it can contribute much to virulence factor production.

## Discussion

Our model of transmission of an obligate killing bacteria shows a few key features. First, the fitness landscape has a maximum QS threshold value above which the bacterial are unable to cause enough damage to kill the host and transmit to further hosts. This cliff-edge upper limit comes from two features of the system: virulence factors that protect the bacteria and damage the host are only produced when bacterial density reaches a threshold detected by QS and host damage must reach a threshold before the host dies and transmission can occur. For low host background mortality, this generally leads to an optimal QS threshold value very close to the cliff-edge of the fitness landscape. In the case of high host background mortality, the optimal QS threshold value is significantly lower and away from the edge, which is intuitive given that the bacterial transmission requires killing the host before it dies from other causes. The second feature is that the fitness landscape also has a maximum fraction of immunosuppressive virulence factors above which bacterial fitness drops to zero. This cliff edge limit arises due to the threshold damage required for host death and bacterial transmission: above this threshold, bacteria invest too little in destructive virulence factors and the host cannot be killed. In all cases, the optimal allocation to immunosuppression factors is very close to that cliff edge. Thus, our model predicts that one or both of the QS threshold and allocation to immunosuppression parameters evolve close to the point where bacterial fitness drops off drastically. This suggests that mutations with large negative or lethal effects could be relatively common for one or both of these traits once they are close to their optimal values.

Virulence factor production imposes a metabolic cost by diverting resources away from growth and generating toxic by-products, but direct experimental quantification of these costs has remained challenging (Ruparell et al., 2016). In our model, the cost of virulence (*ρ*) is incorporated through a reduction in bacterial growth associated with virulence-factor production. This formulation captures the metabolic trade-off between growth and virulence expression, while interactions with the immune response and host damage determine how these costs influence infection outcomes and optimal strategies. Our model assumes that pathogens do not simply “switch on” virulence at random; instead, virulence is a function of the timing of QS activation, which in turn is shaped by trade-offs among bacterial growth, virulence costs, and host immunity, as well as by the presence of initial virulent microbes. Early activation of virulence (lower QS value) for an obligate killer parasite can limit the within-host growth and lead to lower pathogen densities at host death (darker color part of the contour plots) and reduced transmission rate. However, excessive delay can also result in failure to kill the host (white part of the contour plots) because the immune response will take over the infection. Together, these findings support the view that optimal virulence is almost never maximal virulence and instead reflect the need to balance different ecological and evolutionary factors. Using three proxies of microbial fitness, we find that weak host immunity allows pathogens to reach high densities across a broad range of QS thresholds, giving them flexibility in the timing and allocation of virulence factors. By contrast, strong host immunity creates narrower fitness landscapes where more precise QS timing and strategic allocation between immunosuppressive and destructive virulence factors is necessary for high bacterial fitness. Virulence factor cost also shrinks the fitness landscape but to a much less significant degree than host immunity strength.

These patterns have clear evolutionary implications. Pathogens facing weak host defenses and low virulence costs should experience weaker selection on QS thresholds, which could maintain diversity in those thresholds and allow for a broader range of viable strategies. In contrast, those under strong immune pressure and paying high virulence costs face stronger selective constraints on the range of QS activation threshold values. We expect that opportunistic pathogens or those encountering novel hosts might fall into the first category, while pathogens with longer coevolutionary histories with their hosts are more likely to experience the latter type of strong selective pressure.

A key result of our analysis is that the optimal quorum-sensing threshold is not a fixed quantity but depends on how microbial fitness is measured, which is a function of the ecological context of transmission. When host background mortality is low, fitness is proportional to the bacterial density at host death (*B*) or by density multiplied by infection duration (*Bτ*) and selection favors high quorum-sensing thresholds and delayed activation, allowing the population to grow before killing the host. In contrast, when host background mortality is low, fitness is proportional to the rate of infectious-microbe production (*B/τ*), delay is costly, and selection favors lower thresholds and more rapid host killing. Thus, the direction of selection on quorum-sensing timing depends not only on within-host dynamics, but also on the transmission dynamics between hosts. What is robust across all three fitness measures is optimal allocation of virulence and the broader structure of the landscape. High investment in immunosuppression is consistently favored, and the overall landscape shows the same basic pattern: low virulence cost and weak immunity produce broad regions of high fitness, whereas high cost and strong immunity produce a much narrower landscape and lower optimal QS threshold.

In our model, bacteria damage the host to release the resources that fuel their growth, so damage feeds back positively on growth rate, but it also carries negative consequences by accelerating host death and provoking immunity. One might expect the strength of this positive feedback to alter the optimal strategy towards more investment in destructive virulence factors, but results in the supplementary material (Figure S1) suggest that this is not the case. Varying the parameters *ν* and *κ*, which govern how strongly bacterial growth depends on host damage, altered the fitness landscape over *B_x_* and *s* quantitatively, including the extent of the viable region, but did not change the qualitative conclusions about optimal immunosuppression or its relationship to the quorum-sensing threshold. Two features of our model may be responsible for preventing damage-mediated growth from shifting optimal virulence factor investment towards destructive factors. First, immunity is induced in proportion to bacterial density (Jent et al., 2019), so faster growth also triggers a stronger immune response, which drives the need for further immunosuppression. Second, stronger damage-mediated feedback increases both the benefits and costs of host damage. Although greater damage releases more resources and promotes bacterial growth, faster growth may also accelerate damage accumulation and host death. Thus, the benefit of increased resource availability may be offset by the cost of reduced host survival, limiting the advantage of greater investment in destructive virulence factors. Together, these effects make the optimal allocation robust to resource-mediated feedback. More broadly, this result suggests that damage-mediated growth feedback does not necessarily change optimal virulence strategies when growth, immune induction, and host damage are dynamically linked, as they are here.

Our results are consistent with previous theoretical work that focuses on how the host immune response strongly influences the optimal growth strategy for parasites that are not obligate killers. For example, Antia and Lipsitch (1997) showed that parasites facing strong and effective immune responses tend to have higher optimal growth rates, because slow growth would lead to rapid clearance before the population reaches high density, whereas weaker immune responses favor slower growth that prolongs host survival and increases transmission opportunities. Although their model optimizes growth rate rather than the timing of virulence activation, the same underlying logic applies in our system. Here, under strong immunity, pathogens must act quickly by activating virulence early to avoid clearance. This pattern is clearly reflected in our contour plots. Under inefficient immune responses (top row of Figure 5), the high-fitness region is broad, indicating that microbes can afford to wait longer periods of growth before activating QS. Delayed QS activation can keep the host alive longer, which allows the population to reach higher densities, thereby increasing the transmission opportunities. In contrast, when the immune response is efficient, the viable region becomes highly restricted, and microbes must reach the QS activation threshold quickly to avoid clearance. As shown in the second row of Figure 5, delayed activation under strong immune pressure leads to the extinction of the microbial population. This highlights the importance of early virulence expression in such environments.

Our results further demonstrate that the presence of an initial virulent subpopulation can significantly influence infection dynamics, especially when virulence cost is low and immunity is weak. Comparing infections with and without initial virulent cells (*B_v_* = 0 vs. *B_v_* = 1) shows that early heterogeneity changes how infections develop. When *B_v_* = 0, the production of virulence factors depends entirely on the nonvirulent bacterial density reaching quorum-sensing threshold, so if the nonvirulent population reaches that threshold too slowly, the infection may fail, particularly at high *B_x_* where virulence may never activate in time to reach the lethal damage threshold. In contrast, when a small virulent subpopulation is present from the beginning *B_v_* = 1, virulence factor production begins earlier, so infection success becomes less dependent on the timing of quorum sensing activation. This broadens the range of QS thresholds compatible with successful infection. This effect is strongest only under low virulence cost and weak immunity, where early virulence factor production does not greatly reduce bacterial growth and the population can persist long enough to cause lethal damage. A similar kind of phenotypic heterogeneity has been observed in pathogens such as *Salmonella typhimurium*, where populations maintain both virulent and nonvirulent cells despite sharing the same genes, which is thought to help sustain cooperative virulence (Diard et al., 2013). Our model captures the effect of an initial virulent seed, but not the full cooperation-cheating dynamics seen in those systems.

Most theoretical and empirical studies of virulence evolution have focused on the optimal level of virulence, typically predicting whether selection favors low, intermediate, or high host exploitation depending on transmission trade-offs. In contrast, our model generates several novel predictions that distinguish it from classical virulence evolution theory. First, our QS-based approach reveals that virulence may actually evolve to be lower than theoretically optimal to avoid crossing critical immune thresholds, essentially avoiding a “cliff’s edge” where small changes in timing lead to catastrophic fitness losses. Second, we might expect to see greater diversity in viable virulence strategies than predicted by other models because the density-dependent nature of QS creates stronger positive feedback on damage. Third, our model reveals that timing becomes as important as intensity in virulence evolution. Timing here emerges as a critical determinant of fitness, and it needs to be balanced strategically between the maximum microbial load and killing the host before it starts recovering.

Some recent work has also shown that timing alone can shape virulence evolution. For example, MacDonald et al. (2022) showed that in obligate killer parasites, host phenology alone can lead to intermediate virulence by constraining when transmission can occur, as parasites must ensure that the host dies just before the end of the activity period. Killing too early leads to environmental decay of progeny, while killing too late prevents transmission entirely. Our model shows that an analogous timing problem arises at the within-host level. Rather than seasonal host availability, the best time to activate virulence depends on the balance between bacterial growth and the host immune response. This suggests that the timing of virulence is important not only across hosts but also within a single infection. Finally, by explicitly modeling resource allocation between immunosuppressive and destructive virulence factors, rather than treating virulence as a single trait, our framework predicts that pathogens can be selected on two different axes: when to activate virulence, set by the quorum-sensing threshold, and how to allocate it, set by the balance between immune evasion and direct damage. Across all conditions we examined, high investment in immunosuppression was consistently favored, which indicates that selection on the allocation axis is strong and largely independent of the optimal activation threshold.

In our model, we assume a smooth and simplified immune response, whereas real host dynamics are often more complex. For example, Tate and Graham (2017) shows that immune activity can be non-monotonic over time and strongly influenced by pathogen density, which makes it difficult to interpret the strength of immune activity independently. These complexities may affect the timing of immune control and, consequently, the predicted timing of virulence activation and infection outcomes. Our model does not include social interactions, such as the presence of nonproducing “cheater” strains that can benefit from virulence factor production without paying its cost. Since virulence factors are regulated by quorum sensing and carry a cost, they can act as public goods within the microbial population and may be vulnerable to such exploitation. This creates the possibility that nonproducers will benefit from virulence without paying the cost. When the number of cheaters exceeds the number of producers, there won’t be enough damage to kill the host, and no transmission will occur. Including cheater dynamics as an extension of our work could change the balance between growth and virulence and shift the optimal timing of quorum-sensing activation. It would also be interesting to see whether these optimal strategies remain stable when such exploitation is present.

Our theoretical framework raises some important questions that could be tested experimentally, given the key unknowns summarized in Table 1. The most fundamental is that we do not have good data on how much QS thresholds actually vary in nature, and how natural bacterial strains allocate their limited resources between immune evasion and direct damage. Existing evidence suggests that such variation is plausible. In free-living *Bacillus subtilis*, the ComQXPA quorum-sensing system is highly polymorphic among closely related strains, which fall into distinct “pherotypes” and evolve faster than housekeeping genes (Stefanic and Mandic-Mulec, 2009). This shows that quorum-sensing systems are under active diversifying selection in nature. However, variation in QS activation thresholds has not, to our knowledge, been directly measured across natural strains. There is also evidence that selection within the host can generate variation in quorum-sensing regulation. In chronic *Pseudomonas aeruginosa* infections, heterogeneous bacterial populations arise from a single infecting clone, and quorum-sensing mutants (particularly *lasR* variants) are repeatedly selected over the course of infection (Zhao et al., 2023). Measuring how quorum-sensing thresholds and virulence-factor allocation vary across natural strains, and how that variation relates to host immune strength, would provide a direct test of our predictions.

A further, largely unexplored dimension is that hosts in some cases have evolved to produce quorum-quenching compounds that interfere with bacterial QS signaling, potentially as a form of defense mechanism. For example, the moon jellyfish *Aurelia aurita* produces QQ proteins that increase when exposed to pathogens and alter bacterial community composition (Weiland-Bräuer et al., 2019). If QQ production increases with immune strength, our model predicts these effects would compound. Quorum-quenching would make it harder for bacteria to reach the density to trigger virulence, so bacteria would be favored to activate earlier at a lower threshold before immunity clears them. This will push the optimal QS threshold even lower under strong immunity. The most direct way to test these ideas would be experimental evolution studies where researchers manipulate immune pressure on bacterial populations and then track how both QS activation thresholds and virulence factor investment evolve over time. This kind of work would tell us whether our theoretical predictions actually match what happens when bacteria face real evolutionary pressure.

## Conclusion

Quorum-sensing regulation fundamentally alters virulence evolution as if affects the pathogen is able to time its virulence factor production. Our results show that pathogen fitness depends not only on how much virulence factors are produced, but also critically on when virulence is activated relative to microbial growth and host immune dynamics. Because quorum sensing introduces strong density dependence into virulence expression and host damage must reach a lethal threshold before the pathogen can be transmitted to new hosts, small changes in activation timing can lead to sharp transitions between successful host killing and transmission failure. These cliff-edge dynamics can favor more conservative or highly tuned virulence strategies rather than simple maximization of virulence.

Our model also highlights how immune pressure and virulence costs jointly shape the allocation between immune-suppressing and host-damaging virulence factors, potentially contributing to the substantial variation in quorum-sensing behavior observed across bacterial strains. More broadly, these results suggest that understanding virulence evolution requires considering not only how much damage pathogens cause, but also when virulence is expressed and how different virulence functions are coordinated throughout infection. Future experimental work tracking both QS threshold variation and virulence factor allocation in natural populations will be crucial for testing these theoretical predictions.

## Ethics

This work did not require ethical approval from a human subject or animal welfare committee.

## Data accessibility

All simulation and plotting code are contained in Jupyter notebooks at GitHub (and Zenodo for final submission)

## Declaration of AI use

AI-assisted technologies were used to help proofread small parts of this manuscript and for some Julia code generation, but not for manuscript text generation.

## Authors’ contributions

R.R: investigation, developing simulation code, visualization, writing - original draft; writing - review and editing; A.T.T.: conceptualization, investigation, visualization, writing — review and editing; J.V.C: investigation, writing — review and editing.

All authors gave final approval for publication and agreed to be held accountable for the work performed therein.

## Supplementary material

We examine how the density-based fitness landscape (equation 10, *R*_0_ *∝ B*) changes with the damage-mediated growth parameters *ν* and *κ* for all four combinations of virulence cost and immune efficiency conditions in the main text. Our results (Figure S1) show that the qualitative structure of the landscape is overall unchanged. In all cases, fitness is maximized at high immunosuppression; the optimum under inefficient immunity remains at high quorum-sensing thresholds and high immunosuppression, whereas under efficient immunity it shifts toward lower thresholds.

The two parameters affected the landscape differently. Varying *ν* had little effect when *κ* was small, and only modest effects at large *κ*. In contrast, *κ* had a clear effect. At *κ* = 2, the viable region covered most of the *B_x_* range, but at *κ* = 5 and 10, it became restricted to a much lower threshold. This is because increasing *κ* weakens the damage-driven growth boost, so bacteria grow more slowly and can no longer reach the higher quorum-sensing thresholds before the infection ends. So the high *B_x_* strategies drop out of the viable region, shrinking it toward lower thresholds. But importantly, the fitness optimum remained the same, which means microbes get higher fitness for immunosuppression and for higher quorum-sensing thresholds as long as they’re in the viable region. Overall, damage-mediated growth mainly changed the size of the viable region, especially through *κ*, without changing the qualitative pattern for the optimal strategy, which shows the robustness of our main results.

**Figure S1:**
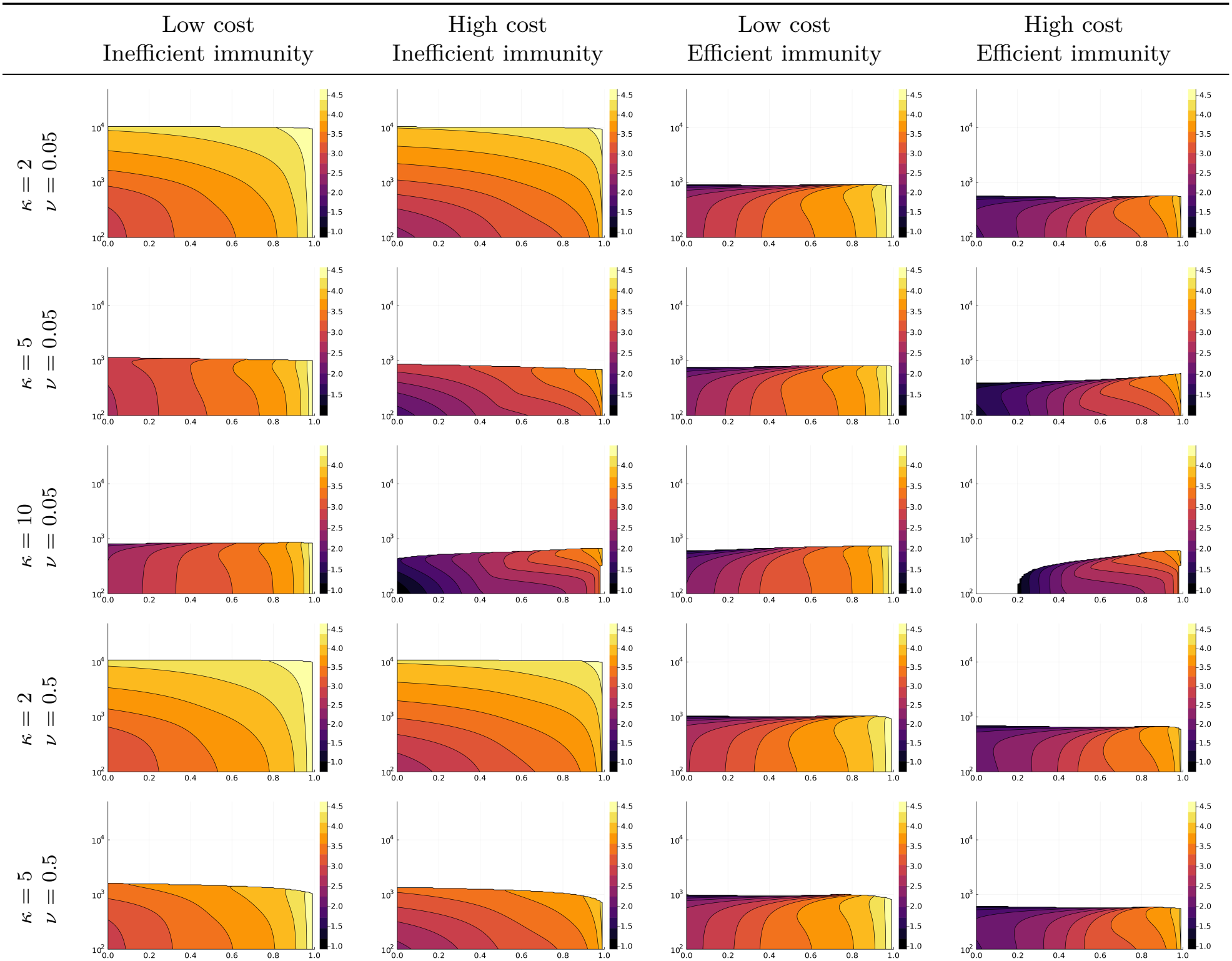
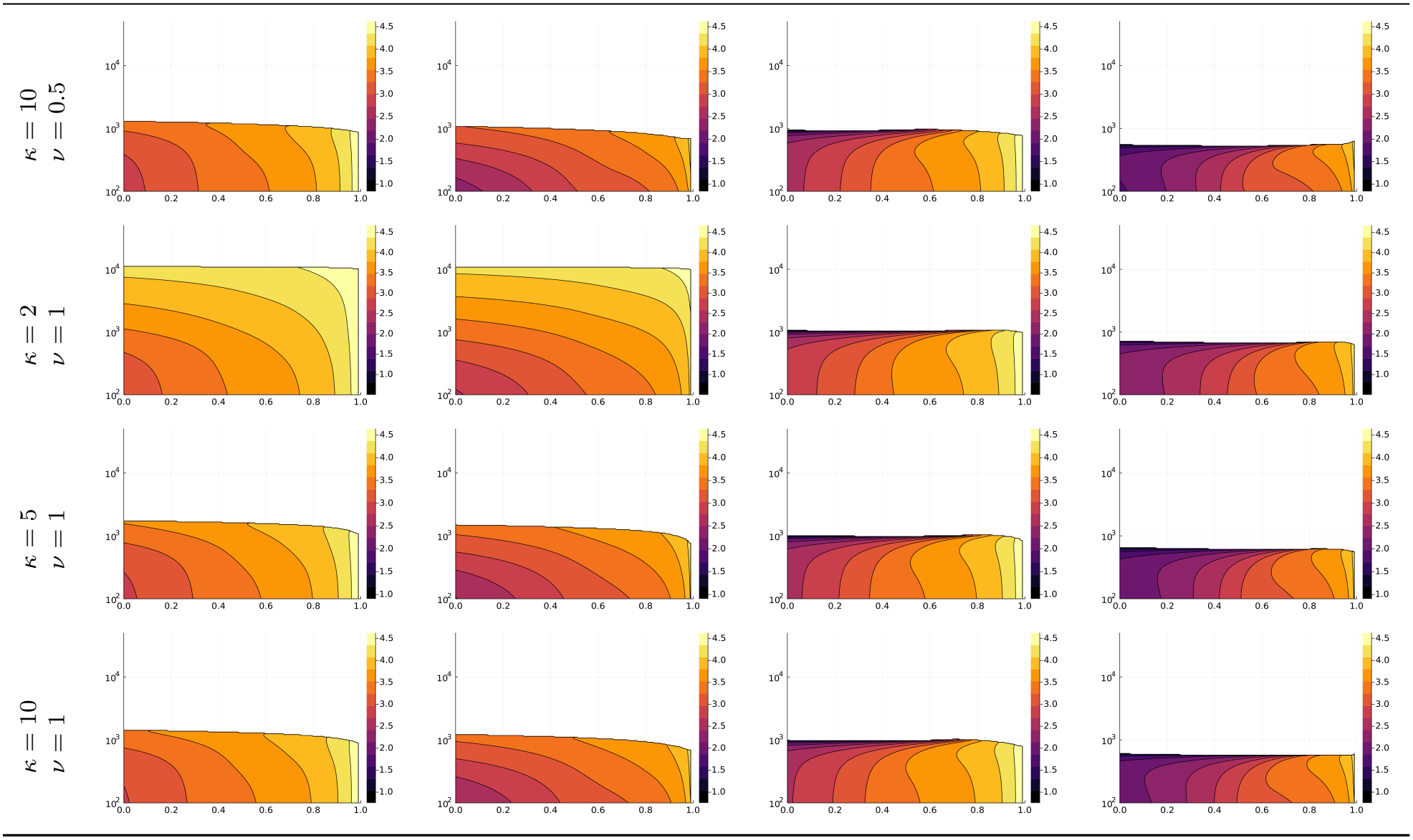
Sensitivity of the fitness landscape (*B*) to the damage-mediated growth parameters *ν* and *κ*. Fitness measured as bacterial density at host death across the immunosuppression allocation *s* (x-axis) and quorum-sensing threshold *B_x_* (y-axis, log scale), shown for all four combinations of virulence cost and immune efficiency and nine settings of the damage-mediated growth parameters (*ν* = 0.05, 0.5, 1 and *κ* = 2, 5, 10). Varying *ν* has little effect, whereas increasing *κ* shrinks the range of quorum-sensing thresholds. This shows that damage-mediated growth alters the size of the viable region without changing the qualitative pattern for the optimal strategy. All other parameters at their default values (Table 2).

